# Causal inference in scalable feedforward networks for multisensory integration across reference frames

**DOI:** 10.64898/2026.12.08.772350

**Authors:** Arefeh Farahmandi, Gunnar Blohm

## Abstract

To guide accurate movements, the brain has to infer the causal structure underlying multisensory signals. It must decide whether two sensory signals come from a common cause and should be combined, or from separate causes and should be kept apart. The hand we see and the hand we feel are usually the same hand, but in the rubber hand illusion they are not, and combining them distorts the perceived position of the hand. Humans make this causal decision in a way that is consistent with Bayesian causal inference. However, whether the brain needs a dedicated mechanism to perform this inference is unknown. Existing network models are either designed rather than trained, or trained with an explicit causal read-out. Here, we asked whether a network trained only to estimate the position of the hand and its uncertainty develops causal inference without dedicated machinery. We introduced causal structure to the inputs of our recent feedforward network, which reproduced the empirical principles of multisensory integration across reference frames. On each trial, the visual and proprioceptive signals came either from the hand (one object) or from two separate objects. The network estimated the position and uncertainty of both objects in body coordinates, across different eye positions. No input, unit or output of the network reported the causal structure or the prior probability of a common cause. Interestingly, the network achieved near-optimal causal inference. Its implied weight on fusion followed the Bayesian posterior trial by trial, consistent with model averaging. Across different priors on a common cause, the disparity at which the network stopped combining the signals followed the Bayesian prediction. In addition, our network reproduced the behavioral signatures of causal inference reported in humans. The bias, the shift of the estimated hand position from the proprioceptive signal toward the visual signal, first grew and then fell with disparity. At the level of single units, the network developed congruent and opposite units, as found in multisensory brain areas, and their balance depended on the causal task. This predicts that multisensory areas may contain more neurons with opposite tuning when the task requires segregation. Together, these results show that the posterior over causal structure emerges in a simple feedforward network trained only to estimate position and uncertainty. This suggests that the brain may perform causal inference within feedforward multisensory networks, without dedicated machinery for causal structure estimation.

## 1 Introduction

The nervous system constantly combines uncertain information from different sensory modalities to form an integrated understanding of the causes of sensory signals. When we reach for a cup, we combine two types of sensory signals about our hand: visual information, by which we see where the hand is, and proprioceptive information, by which we feel where the hand is. Combining these two sources of information gives us a more certain estimate of the hand position than either sense alone [1, 2]. However, in the rubber hand illusion, the nervous system combines visual and proprioceptive information even though each signal comes from a distinct object [3], and this pulls the estimate away from the real hand. Therefore, inferring the causes of the received information is central to multisensory perception, and the way we combine pieces of information must depend on their causal relationships [4, 5]. This leads to a central question: how does the brain perform causal inference? Does a neural circuit that performs cue combination need a dedicated machinery to infer the causal structure?

Previous studies have proposed that cue combination in human multisensory perception is well described as probabilistic Bayesian inference [1, 6, 7]. In the Bayesian framework, when we combine different sensory signals, each signal is weighted by its reliability, the inverse of its variance, so the combined estimate lies closer to the more reliable signal [8, 9]. This has been shown in experimental studies in humans across different modalities and tasks [1, 2, 10]. This principle supports a broader probabilistic view of perception, in which the nervous system represents not only an estimate but also the uncertainty attached to it [7, 8]. While the Bayesian framework explains how two signals are combined, whether they should be combined is an inference problem, which Körding et al. [11] formalized that as Bayesian causal inference. In this framework, there are two hypotheses: either both sensory signals come from one cause (*C* = 1), or each signal comes from a separate cause (*C* = 2). The posterior probability of each hypothesis is computed from the measurements of the two sensory signals. Körding et al. [11] then showed that model averaging, which weights the estimate under each hypothesis by its posterior probability, gives an estimate that is consistent with experimental data [12]. Other strategies for making a causal decision have also been proposed across different datasets, such as model selection, which chooses the more probable hypothesis, and probability matching, which picks one hypothesis at random in proportion to its posterior probability. [11, 13–16].

The prior probability that two signals share a common cause is an important quantity in Bayesian causal inference. It determines how much two signals can disagree before they are no longer combined. A high prior leads to combining the signals even when they disagree. A low prior leads to keeping them separate, even when they agree well. Importantly, this prior is not fixed and it changes with recent experience [12]. In a task where observers counted flashes and beeps, the prior was higher when the previous trial had a small difference between the number of flashes and beeps [12]. This effect became weaker for trials further back in the sequence [12]. Even a short exposure to pairs that are always congruent or always incongruent can change the prior [17]. Thus, a model of causal inference has to handle more than one prior value. It has to keep the correct relationship between the prior and the decision to combine or separate signals across all prior conditions.

Despite the established literature showing that human sensory perception is consistent with Bayesian causal inference, few studies have addressed the neural mechanisms underlying causal inference. In the brain, this computation is spread across a cortical hierarchy: sensory areas represent each signal separately, posterior intraparietal sulcus combines them, and anterior intraparietal sulcus takes into account the uncertainty about the causal structure [18]. At the level of single neurons, experimental studies found two subpopulations of multisensory neurons: congruent cells, which prefer the same direction for both cues, and opposite cells, which prefer opposite directions [19]. Computational studies have linked causal inference to the balance between the activity of these two subpopulations [20]. Opposite cells are thought to encode the disagreement between the cues, which is exactly the quantity that causal inference requires [21, 22]. Rideaux et al. [20] found both types of units in a network trained on visual and vestibular motion. They showed that congruent units mainly promoted the network’s decision to combine the cues, and opposite units mainly promoted decision to separate cues. However, in terms of physiological plausibility, Rideaux et al. [20] trained their network with dedicated binary units, which report whether the two signals differed by more than a fixed criterion. In addition, Orhan and Ma [23] trained generic neural networks on nine probabilistic tasks, including causal inference, with only the correct answer as feedback on each trial, and the networks reached near-optimal performance. In their causal-inference task, however, the network reported the causal structure as its output. There are also circuits that arbitrate between causal structures without supervision, but they are hand-built rather than trained [22, 24, 25]. No trained network without a causal read-out has been tested under different priors, and it is unknown whether any class of units is necessary for the behavior in such network.

In this study, we asked whether a network trained only to estimate the position of the hand and its associated variability across different eye positions develops causal inference. We used our recent feedforward network, which reproduced the empirical principles of multisensory integration across reference frames [26], and added causal structure to its inputs. We trained the network on the analytical solution of Bayesian causal inference, with the same architecture and the same multisensory integration task. On each trial, the visual and proprioceptive signals came either from the hand (one object, *C* = 1) or from two separate objects (*C* = 2). The network estimates the position of the hand and its associated variability from each sensory signal separately. Therefore, if the signals come from one source, they should be fused and the two estimates should be pulled together, and if they come from separate sources, they should be segregated and the two estimates should stay apart. However, no specific input, unit or output of the network reported the causal structure or the prior probability of a common cause in the training process. Interestingly, the network achieved near-optimal causal inference. It developed both congruent and opposite units, and we show that the balance between them depends on the causal task. In addition, we tested the network under different prior probabilities and show that its causal behavior is recovered at each prior. These results demonstrate that the posterior over causal structure emerges in a feedforward network trained only to estimate position and uncertainty. This suggests that the brain may perform causal inference within multisensory networks, without dedicated machinery for causal estimation.

## 2 Materials and methods

In this work, we asked whether a feedforward network that estimates the position of the hand and its associated variability from visual and proprioceptive inputs across different eye positions develops causal inference. To answer this question, we first defined a task in which an observer estimates the position of the hand from visual and proprioceptive information. Next, we specified the generative model that produced the trials, in which the two signals either share a common cause or arise from two separate causes. We then derived the analytical Bayesian observer for this generative model and used its estimates as the training targets. After training, we recovered the network’s implied fusion weight from its behavior and compared it with the analytical observer across different priors on a common cause. We then examined the layers and units of the network to find the mechanism it uses to perform causal inference. Finally, we compared our network with behavioral and modeling studies of causal inference. Below, we describe each of these steps in detail.

### 2.1 Task

We can estimate the position of our hand from two different types of sensory information. First, we can estimate it from where we feel our hand. This is proprioceptive information, and it is encoded in body coordinates. Second, we can estimate it from where we see our hand. This is retinal information, and it is encoded in eye-centered coordinates. Retinal information can be transformed into the body reference frame by combining it with the proprioceptive sense of eye orientation [27]. This is the task we designed in our work (Fig. 1A).

**Figure 1.**
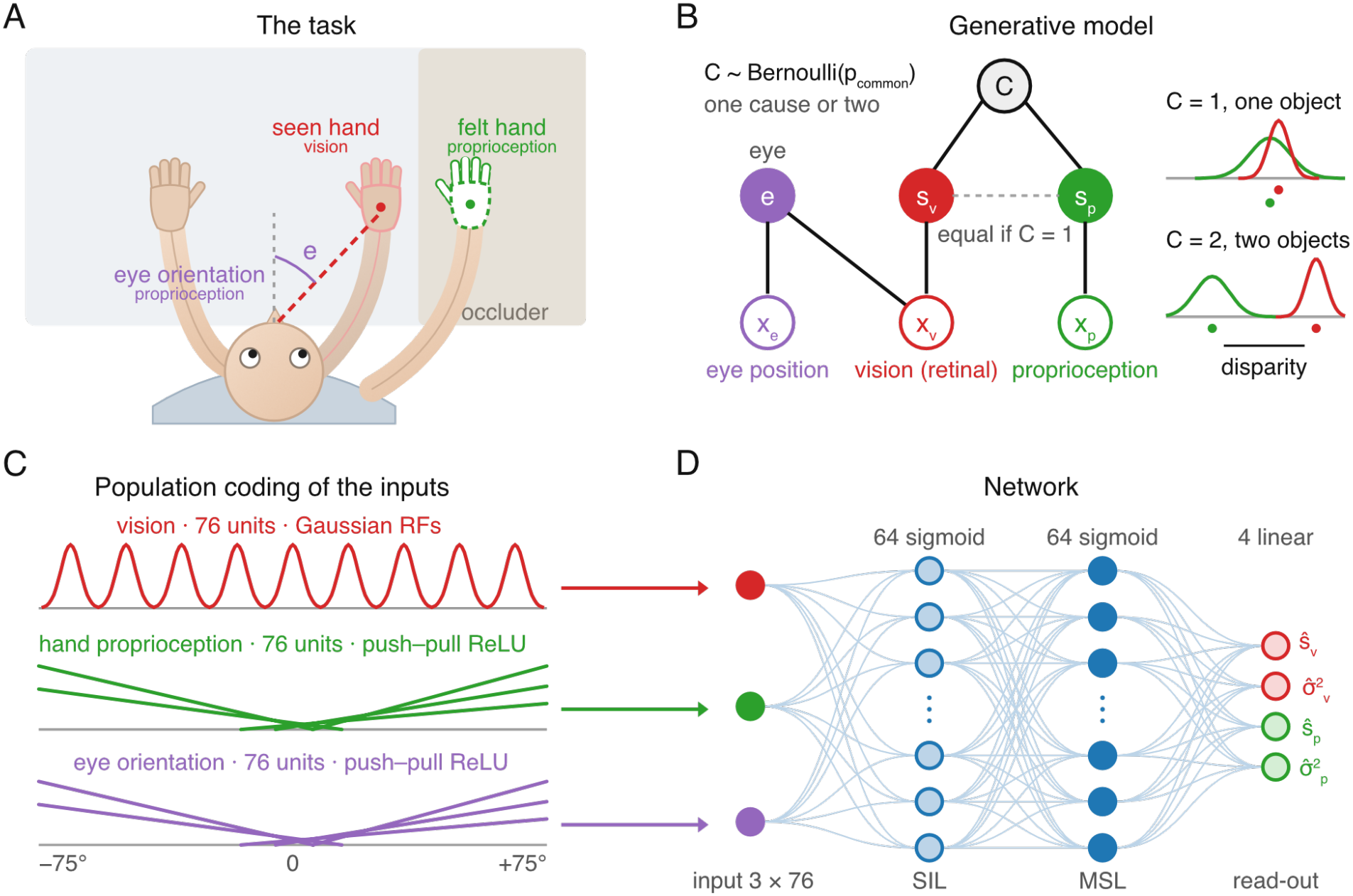
Task and network architecture. **A**, The observer sees a hand through vision (red) and feels a hand through proprioception (green), while the eyes point at an angle *e*, which is sensed through another proprioceptive signal or through efference copy.. Our network estimates the position of the hand from these two types of sensory information. Combining them does not always lead to an accurate estimate. For example, if we put an occluder to hide the hand and put a rubber hand closed enough to it, two signals that come from two different objects are combined, which produces the rubber hand illusion. **B**, The causal structure *C* is drawn with probability *p*_common_ of a common cause. Under *C* = 1, the visual source *s*_*v*_ and the hand *s*_*p*_ are one object; under *C* = 2, they are two independent draws from the same prior. *x*_*e*_, *x*_*v*_ and *x*_*p*_ are our three noisy measurements, **C**, Each measurement is encoded by 76 Poisson units, with Gaussian receptive fields for vision and push–pull units for the hand and the eye. **D**, The network has two hidden layers of 64 sigmoid units: the sensory input layer (SIL) and the multisensory layer (MSL). It has a linear read-out of four units: the mean position of seen hand and its variance, and the mean position of the felt hand and its variance.

On every trial, one of two conditions is true. Either both signals come from one object, under a common cause (*C* = 1), and the observer should fuse them. Or the two signals come from two objects, under separate causes (*C* = 2). This is the rubber hand or virtual hand situation, and the observer should keep the two signals segregated. The observer is never told which one is the case. It must infer the causal structure from the disagreement between the two signals and from the uncertainty of each signal on the current trial.

All training targets are in body coordinates: the estimated position of the visual source and its variance, and the estimated position of the hand and its variance. We set the target for the visual source in the body reference frame, rather than in eye-centered coordinates, because this forces the reference-frame transformation under both causal conditions. If the estimate of the visual source could stay retinal, the network could take a shortcut on *C* = 2 trials, where vision is not combined with anything, and skip the transformation entirely. The transformation would then happen only on the trials where the two cues are fused, and the two computations we wish to separate would be confounded.

### 2.2 Generative model

For each trial, we draw *C* from a Bernoulli distribution with parameter *p*_common_, the prior probability of a common cause:

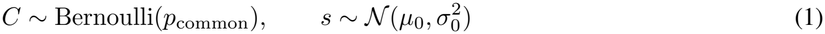

where *C* = 1 denotes one source and *C* = 2 denotes two sources, *s* is the shared source position, and *μ*_0_ and 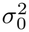 are the mean and variance of the prior over source position. The value of *C* determines whether the visual and proprioceptive signals come from the same source. *s*_*v*_ is the true position of the visual source, and *s*_*p*_ is the true position of the hand. 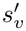 and 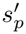 are independent draws from the same prior as *s*, and they are used on trials where *C* = 2. *e* is the true eye position, *μ*_*e*_ and 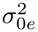are the mean and variance of the prior over eye position

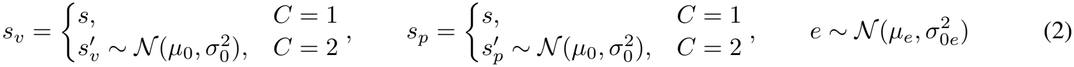

We can now construct the measurement of each signal:

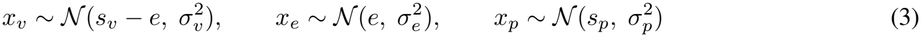

where *x*_*v*_ is the noisy retinal visual measurement, *x*_*e*_ the noisy eye-position measurement, and *x*_*p*_ the noisy proprioceptive measurement. The quantity *s*_*v*_ *− e* is the retinal position of the visual source. 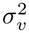, 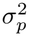and 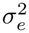 are the visual, proprioceptive and eye measurement variances on each trial. Each variance is drawn uniformly from its own range, independently of *C*.

In the generative model, *p*_common_ is used only once, in the Bernoulli draw of Equation 1, and it does not affect any other variable of the trial. In addition, under *C* = 2 we draw both sources from the same prior, with the same mean as the single source under *C* = 1. If the two priors differed, the statistics of the cues would differ between the two values of *C*, and the network could classify the causal structure from this side channel rather than from the agreement between the cues.

For the configuration of our main network, we set the prior probability of a common cause to *p*_common_ = 0.5. The source positions and the eye position were drawn from the normal distributions *N*(0, 100) and *N* (0, 81), respectively, with variances in deg^2^. The visual, proprioceptive and eye variances were sampled uniformly from the ranges (1.0, 1.2), (4.0, 4.5) and (3.7, 4.2) deg^2^, respectively.

### 2.3 Analytical Bayesian observer

The training targets were produced by the exact Bayesian observer for the generative model of Equations 1 to 3. This observer receives the three measurements and their corresponding variances. It first transforms the retinal measurement into the body frame. Next, it computes the posterior probability of a common cause and averages the two hypotheses under that posterior.

#### Reference-frame transformation

The retinal measurement and the eye measurement both depend on the true eye position, so the observer first combines the eye measurement with its prior:

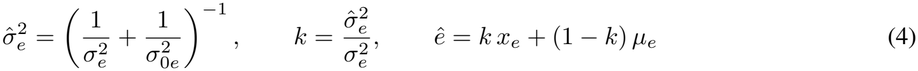

where 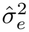 is the posterior variance of eye position, *k* is the reliability weight given to the eye measurement, and *ê* is the posterior mean estimate of eye position. The observer then transforms the visual measurement into body coordinates:

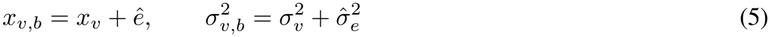

where *x*_*v,b*_ is the body-frame visual measurement and 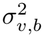is its variance.

#### Two causal hypotheses

Under a common cause, the observer combines the two body-frame measurements and the prior into a single, fused estimate:

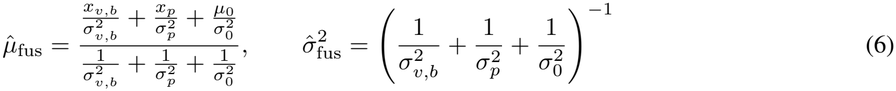

where 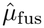 and 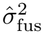are the fused mean estimate and its variance. Under separate causes, the observer combines each cue with the prior alone:

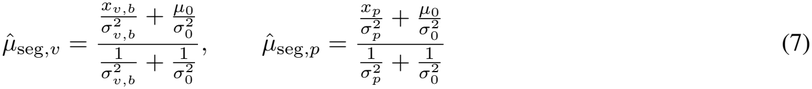

where 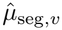 is the segregated, vision-only estimate of the visual source and 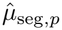 is the segregated, proprioceptive-only estimate of hand position, with variances given by the corresponding inverse precisions.

#### Evidence for each hypothesis

To weigh the two hypotheses, the observer computes the probability of the two measurements under each hypothesis:

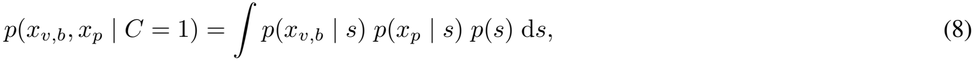

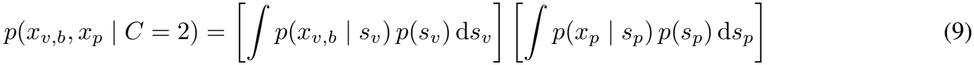

The *C* = 2 expression factorizes into two separate integrals because the two sources are drawn independently. All the terms in the integrals are Gaussian, which gives a closed-form solution [11]:

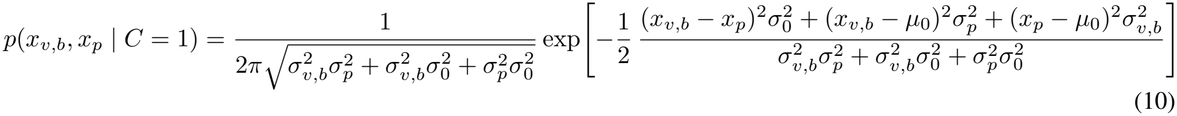

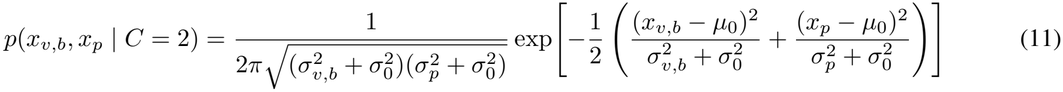

The disparity between the two cues, (*x*_*v,b*_ − *x*_*p*_)^2^, appears only in the *C* = 1 likelihood. So, the evidence for a common cause depends on how far apart the two measurements are, weighed against how far each of them is from the prior mean.

#### Causal posterior

The posterior probability of a common cause follows from Bayes’ rule, by combining the two likelihoods with the prior probability of a common cause [11]:

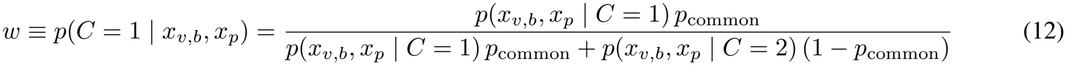

where *w* is the posterior probability of a common cause on this trial. Note that *w* is a trial-wise posterior that changes with the measurements, whereas *p*_common_ is a single constant for each network. In practice, we computed Equation 12 from the log-likelihoods, to avoid underflow at large disparity.

#### Model averaging

The observer combines the two hypotheses by model averaging [11]. This gives two estimates, each with a mean and a variance: one for the seen hand and one for the felt hand. Throughout this paper, we call the estimated position of the visual source the *seen hand*, and the estimated position of proprioceptive source the *felt hand*. Under a common cause they are the same hand; under separate causes, the seen hand is a different object, such as a rubber hand.

For the seen hand:

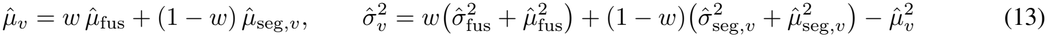

For the felt hand:

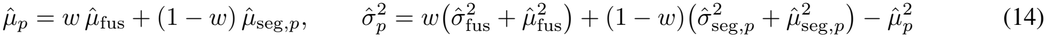

Where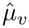 and 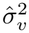are the target mean and variance of the seen hand, and 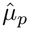 and 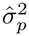 are the target mean and variance of the felt hand. These four values are the four training targets of the network. The variance is the full mixture variance given by the law of total variance [28, 29]. Both mean positions share the same fused estimate. So, the more the observer relies on fusion, the closer the seen-hand and felt-hand estimates are to each other.

### 2.4 Network architecture and training

The network is a feedforward network with an input layer, two hidden layers, the sensory input layer (SIL) and the multisensory layer (MSL), and a linear read-out (Fig. 1D). This architecture is unchanged from Farahmandi et al. [26]. The input layer has three groups of sensory input units: visual information about hand position, proprioceptive information about hand position, and proprioceptive information about eye position. As in our recent work [26], we encoded visual information with Gaussian receptive fields tiling the visual field, and the two proprioceptive signals with linear push–pull units.

Similar to our recent work, we assumed that the network represents the estimated positions in a population code at the MSL. To translate this population code into its behavioral (or psychophysical) counterpart, we added a linear read-out layer with four units: two for the position mean and variance of the seen hand, and two for the position mean and variance of the felt hand. The logic was that if the MSL represents the correct estimates in a distributed fashion, then we should be able to read them out directly, as other brain areas would do. The network therefore learns to map the population code onto the mean and variance of each source. The only structural difference from Farahmandi et al. [26] is that the read-out has four units here rather than two, because the present task needs an estimate and a variance for each of the two sources.

We trained every network with Adam at a learning rate of 0.001 and a batch size of 256, for up to 300 epochs. We generated 50,000 trials and split them 0.7 / 0.15 / 0.15 into training, validation and test trials. We stratified the split within posterior decile bins, so that the held-out set fully covers every decile of the causal posterior.

#### Network variants

The main network of this study was trained with *p*_common_ = 0.5. When we refer to a network with another prior, we mean a network that differs from the main network only in the value of *p*_common_. We also trained a forced-fusion control network that has the same architecture and receives the same inputs. But we trained it on fused targets only, that is, on Equation 6 rather than on the model-averaged estimate. It was therefore never asked for anything causal.

In addition, we ran a cross-prior analysis with eight priors, from 0.2 to 0.9 in steps of 0.1, crossed with three random seeds. This gave 24 independently trained networks, each trained on 50,000 trials. Networks with the same prior differ only in their random seed, and networks with different priors differ only in the value of *p*_common_. Therefore, any systematic difference in behavior across priors can be attributed to the prior.

### 2.5 Data Analyses

We performed several analyses to assess our network to see if it has information about the causal sturcture. We chose the analyses so that each one fails if the network is not performing causal inference. We then investigate the hidden layer units if they replicated the reported neuronal activities associated with causal inference in multisensory integration task across different reference frames. These analyses were similar to those used in previous work ([11, 19, 20, 30, 31]).

#### Read-out accuracy

We performed a quantitative analysis to assess how well the network estimated the position of the seen hand and the felt hand, and the associated uncertainty (variance). To do so, we simulated the network with the 7,500 test trials, which were not included in the training set. Then, for each of the four outputs, we performed a linear regression of the read-out values against the values predicted by the analytical Bayesian observer. This check is not evidence of causal inference: a network could reproduce the four target values well and still reach them by a mechanism that is not Bayesian. The remaining analyses are designed to distinguish these possibilities.

#### Calculation of the implied weight on fusion (posterior of a common cause)

The network has no output that reports the posterior probability of a common cause, which is equal to the weight on fusion (Equation 12). However, if the network combines the two hypotheses as a Bayesian observer does, its outputs should follow the model-averaged estimate:

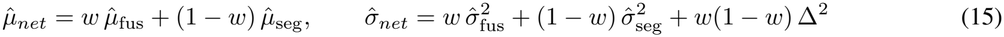

where *w* is the weight on fusion. Therefore, the weight can be read from the outputs of the network in two ways, once from the position output and once from the variance output of a single channel, visual or hand:

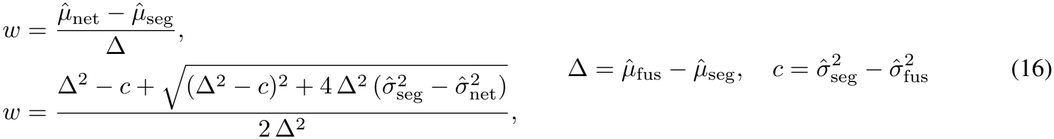

where 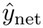 and 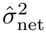 are the position and variance outputs of the channel, 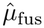, 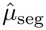, 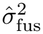and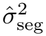 are the fused and segregated estimates of the analytical observer and their variances, and Δ is the gap between the fused and the segregated estimates. The first line solves the position equation of Equation 15 for *w*. The second line solves the variance equation of Equation 15 for *w*, and it is the root of this quadratic that lies in [0, 1]. If the network is Bayesian, both equations recover the same quantity, which we call the implied weight on fusion, and it should follow the posterior of Equation 12.

We use both the position and the variance outputs, because each one fails where the other works. The first formula in Equation 16 divides by Δ, so it cannot recover the weight when the two hypotheses nearly coincide, including at zero disparity. The second formula in Equation 16, in contrast, has a single solution there. *v*(*w*) is a parabola in *w* that opens downward. It equals 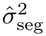 at *w* = 0 and 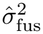 at *w* = 1, and it peaks at 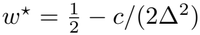. When Δ^2^ *≤c*, the peak lies at or to the left of *w* = 0, so the parabola only decreases on [0, 1], and the variance output gives exactly one value of *w*. When Δ^2^ *> c*, the parabola rises before it falls, so the the second formula from variance output can give two values of *w* which is ambiguous. In this case, however, Δ is large and the first formula from position output is reliable. We therefore read the weight from the variance output when Δ^2^*≤ c*, and from the position output otherwise. In this way, we can recover the weight from both the visual and the hand channels on every trial. Throughout the paper, we report the weight read from the visual channel and use the hand channel as a check.

#### Implied weight as a function of disparity

To examine the causal behavior of our network and compare it with other studies, we needed to see how the implied weight changes with the disparity between the visual and proprioceptive signals. We therefore assigned each trial to the nearest of a set of disparity bin centers from*−*30°to +30°, and plotted each point as the mean of the per-trial weights in that bin, with SEM error bars. We placed the centers more densely near zero disparity, so that every bin contains approximately the same number of trials.

#### Transition fit

To summarize how far apart the cues can be before the network changes from fusion to segregation, we fitted a logistic function of absolute disparity to the per-trial implied weight:

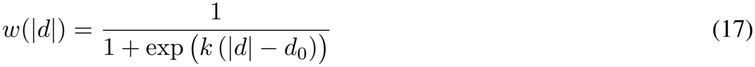

where |*d*| is the absolute body-frame disparity between the cues, *d*_0_ is the fusion-segregation transition point, that is, the disparity at which fusion gives way to segregation, and *k* is the sharpness of the transition. We applied the same fit to the analytical posterior.

#### Comparison with behavioral studies

To compare the causal behavior of our network with behavioral and modeling studies, we ran three analyses on probe trials, each following the design of one study. In each analysis, we applied the same trials to the analytical Bayesian observer of the same prior, so that the network and the observer can be compared.

##### Relative bias

Following Körding et al. [11], we measured how far the estimated felt hand position moves from the proprioception source (*s*_*p*_) toward the visual source (*s*_*v*_), as a fraction of the distance between them:

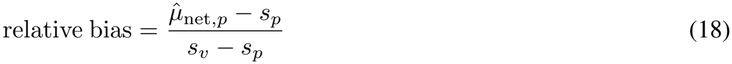

For the probe trials, both *s*_*p*_ and *s*_*v*_ took one of nine positions, from*−*10° to 10° in 5° steps. We used every pair in which the two positions differ and the eye position was straight ahead on all probe trials. For each pair, we generated 4,000 noisy trials. We averaged the pairs with the same disparity and report the mean *±* SEM for each disparity.

##### Hand bias against signed disparity

Following the design of Dokka et al. [30], we fixed *s*_*p*_ at the mean of the prior and shifted the *s*_*v*_ from it by a fixed disparity, with 4,000 trials per disparity. The bias is the difference between estimated felt hand position and the proprioception source, *ŷ*_net,*p*_*−s*_*p*_, and we report its mean with 95% confidence intervals for each disparity.

##### Bias split by the inferred causal structure

Following Dokka et al. [30] and Rideaux et al. [20], we compared the hand bias on trials that the network inferred one cause with trials it inferred two causes. Because our network has no causal decision unit, we split the trials by the implied weight: trials with an implied weight above 0.5 were assigned to one cause, and trials below 0.5 to two causes. To compare the two groups where both inferences are about equally frequent, we used test trials with two causes and input disparity around the fusion-segregation transition point of the network (13.5–31.5°; 266 trials). Here, the bias is the shift of felt hand estimate from the proprioception source(*s*_*p*_) toward the visual source(*s*_*v*_): (*ŷ*_net,*p*_*−s*_*p*_)*×*sign(*s*_*v*_*−s*_*p*_). We compared the two groups with Welch’s *t*-test and report bootstrapped 95% confidence intervals.

#### Variance decomposition

We analyzed the variance outputs. For the mean position estimate, a well-tuned fixed weight and true model averaging produce similar numbers but for the variance estimate they are qualitatively different. Decomposing the mixture variance of Equations 13 and 14 gives

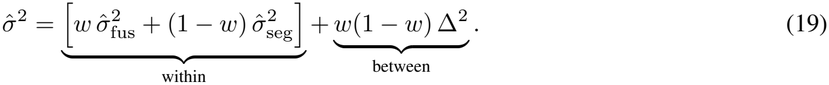

The within component is how noisy each hypothesis is on its own. The between component is how far apart the two hypotheses are (Δ), multiplied by how unsure the observer is about which of them holds (*w*(1*−w*)). The between component is zero at *w* = 0 and at *w* = 1. It is nonzero only when the observer is unsure which hypothesis holds on the current trial, so it measures uncertainty about causal structure. A fixed-weight observer has no such component and reports variance as 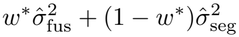 , which traces a flat line across posterior bins. To visualize that, We binned trials into 10 equal-width bins of the analytical posterior. Within each bin we plot the network’s variance output, the analytical mixture, the between component alone (uncertainty about causal structure), and the variance predicted by fixed weight set to the mean posterior, 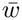 for the main network).

#### Unit-level analyses

To understand which mechanisms in the network lead to causal behavior, we examined the layers and units of the network and compared them with previous neurophysiological and computational modeling studies.

First, we measured the reference frame of each unit. We swept the visual position over *±*15° at each of five eye positions, spaced evenly over *±*9°. For each unit, we fitted how its preferred spatial position moves with eye position. The slope of this fit is the RF shift gain: a gain of 0 means that the unit codes position in body-centered reference frame(spatial code), in the body frame, and a gain of +1 means that it still encodes position in eye-centered reference frame(retinal code).

Second, we computed a congruency index for each unit, adapted from Rideaux et al. [20]. We varied the visual and the proprioceptive cues, one at a time, over *±*20°, while holding the other cue and the eyes at 0°, with each variance at the midpoint of its range. The index is the correlation between the two resulting tuning curves of the unit:

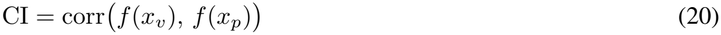

where *f* (*x*_*v*_) is the response of the unit across the visual sweep and *f* (*x*_*p*_) is its response across the proprioceptive sweep. We classified units with a CI above +0.5 as congruent, meaning that they have the same tuning for both cues, and units with a CI below*−*0.5 as opposite. We called the remaining units, which are neither congruent nor opposite, intermediate units, following Rideaux et al. [20]. We computed the same index for the forced-fusion control network.

Third, we performed a lesion analysis on each class of units. We clamped every unit of the class to its mean activation across trials and kept the read-out as trained. We then assessed the effect of the lesion on fusion and segregation in the network’s behavior. To do so, we measured two quantities, both from the implied weight read from the seen-hand output: fusion, the mean implied weight on test trials with |Δ|*≤*2°, and segregation, one minus the mean implied weight on trials with |Δ|*≥*15°. Fusion is 1 when the network fully fuses cues that agree, and segregation is 1 when it fully separates cues that clearly disagree. To test whether clamping the *k* units of one class changes fusion and segregation more than clamping *k* arbitrary units, we also computed a size-matched random baseline. For each class, we drew 100 random subsets of the same size, clamped each subset, and reported where the class lesion falls in this null distribution as a *z*-score.

### 2.6 Code and data availability

Code is available in the Zenodo repository at https://doi.org/10.5281/zenodo.24915781.

## 3 Results

We propose that a network trained only to estimate the position of the hand and its associated variability develops causal inference without dedicated machinery. To test this hypothesis, we first examine how well the network estimates the position of the hand from the different sensory signals it receives. We ask whether it fuses and segregates the signals in the right conditions. Next, we recover from the network’s outputs the weight it puts on the fused and the segregated estimates, which we call the implied weight. We measure this weight trial by trial for different input conditions and ask whether it follows the Bayesian posterior over causal structure. We then test if the network shows the same causal behavior across different priors on a common cause, rather than following a fixed rule learned for one prior. We then look for the causal posterior inside the network, in its hidden layers and in its units, and ask whether any class of units is necessary for the behavior. Finally, we investigate how the reference-frame transformation, which is part of multisensory perception and comes before the causal decision, affects the causal behavior of the network.

### 3.1 Network performance

First, we evaluated the performance of the network to confirm that it had learned the task. To do so, we compared the estimated mean and variance of the seen and felt hand with the analytical solution of causal Bayesian inference (Fig. 2). The regression analysis of the position showed that the predicted values of our network match the desired value with good precision (Fig. 2A,C, *R*^2^ = 0.99 for the two mean channels and *R*^2^ = 0.96 for the two variance channels).

**Figure 2.**
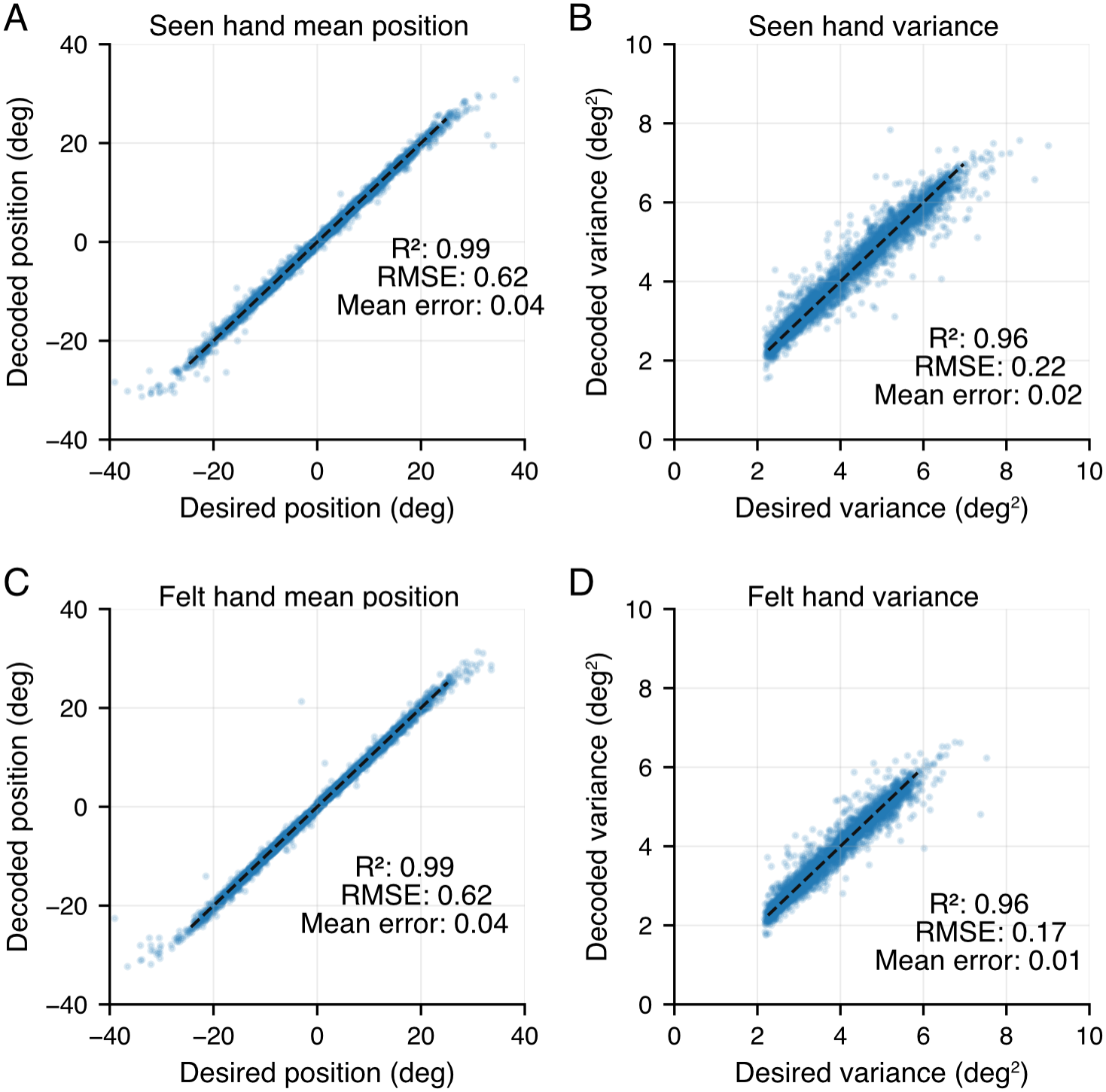
Network performance. **A**, Network estimate of seen hand position compared to the desired value predicted by the analytical solution. **B**, Network uncertainty associated with seen hand position in **A** compared to the desired value predicted by the analytical solution. **C**, Estimated felt hand position by the network according to proprioceptive sensory input compared to the desired value predicted by the analytical solution. **D**, Network uncertainty associated with felt hand position in **C** compared to the desired value predicted by the analytical solution.

After establishing that our network is able to estimate the hand position consistent with the Bayesain solution, we aim to examine if the network has causal behavior.

### 3.2 Presence of causal behavior in the network

The read-out of our network is the position and variance of the felt hand and seen hand. It does not have any explicit information about a common cause. However, we can recover the implicit causal decision of the network on each trial. When two sensory signals are available, there are two possibilities. Either there is one cause, and the two signals should be fused, or there are two causes, and the signals should be segregated. For an ideal Bayesian observer with noisy measurements, the optimal estimate lies between these two regimes. It has been shown that this estimate is a weighted combination of the fused and the segregated estimates, called model averaging [11]. In the optimal Bayesian solution, the weight on the fused estimate is the posterior probability of a common cause, and one minus this weight is the weight on the segregated estimate (see Methods).

We asked whether our network behaves like the ideal observer, that is, whether this weight can be recovered from the network’s estimates of hand position. To do so, we calculated the implied weight of fusion for each trial of the main network and binned it by body-frame disparity (Fig. 3A). The analytical posterior of the ideal observer is shown as a dashed line. As Fig. 3A shows, the implied weight of the network is high at small disparities, where the network fuses the two cues, and falls to zero at large disparities, where the network keeps them separate. Over the whole range of disparity, the implied weight follows the analytical posterior.

**Figure 3.**
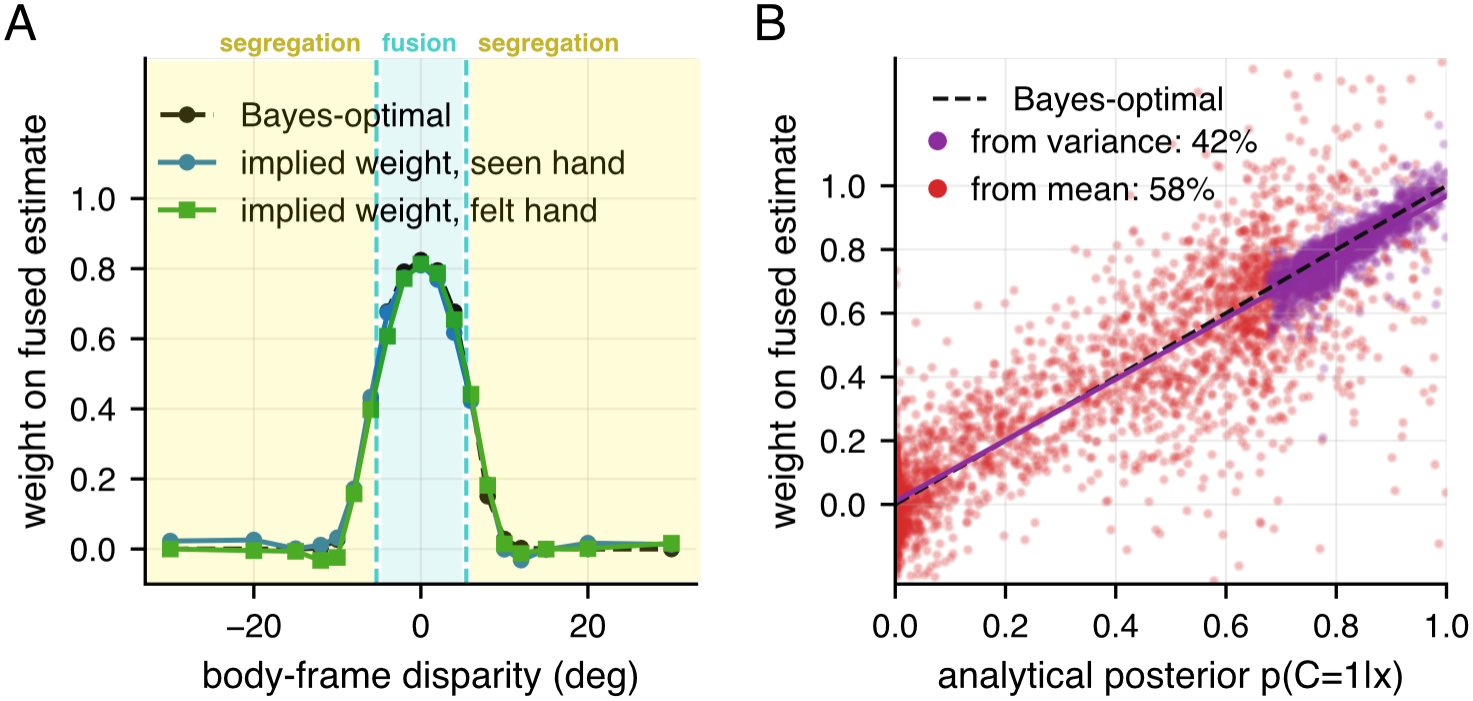
Causal behavior of the network is consistent with the Bayesian optimal solution. **A**, Implied weight on the fused estimate against signed body-frame disparity for the main network (*p*_common_ = 0.5), read from both estimation of the seen hand and felt hand. The dashed line shows the analytical posterior *P* (*C*=1 |x). The implied weight reaches 0.5 at a disparity of 4.92°. We call this the fusion-segregation transition point: beyond it, the estimate puts more weight on segregation than on fusion. The fusion-segregation transition point of the analytical posterior is 5.08°. **B**, Implied weight for each trial calculated from seen hand against the analytical posterior, colored by whether the weight was read from the position or the variance output. The dashed line is the identity line, and the solid line is the fitted line.

Fig. 3B shows the implied weight of the visual channel trial by trial, against the analytical posterior. As explained in Section 2.5, we used both the variance and position outputs of each channel to estimate the network weight. Each point is one trial, colored by the output the weight was read from. On 42% of trials, the weight comes from the variance output, and on 58% of trials it comes from the position output.

Our network reproduced all behavioral studies that assessed causal inference in multisensory integration. In audiovisual localization, the judgment of a common source and the fusion weight are high when the two signals are close, and fall as the disparity grows [11, 18]. In the rubber hand illusion, the illusion is stronger when the rubber hand and the real hand are closer together in space and time [4, 5]. To quantify the transition between fusion and segregation, we fitted a logistic function to the per-trial weight and read off its midpoint, the disparity at which the weight crosses one half (see the shaded region in Fig. 3A). We call this fusion-segregation transition point throughout the paper. The fusion-segregation transition point of the network was 4.92°, against 5.08° for the analytical posterior. This shows that the network stops fusing at the disparity where a Bayesian observer would, and with the same gradualness.

To compare our network with behavioral studies, we quantified the behavior of our network (Fig. 4A–C) in the same way as those studies, and asked whether its causal behavior matches what they reported (Fig. 4D–F). In Fig. 4A, we plotted the relative bias that Körding et al. [11] reported for human observers. This quantity measures how far the network’s estimatation of the felt hand moves from the proprioceptive source toward the visual source, as a fraction of the true distance between them. To make the comparison direct, we used their design (see section 2.5) for two priors, 0.3 and 0.5, and compared each network with its own analytical observer (dashed lines). We used two priors because our main network was trained with a prior of 0.5, while the prior estimated for the human subjects in Körding et al. [11] was 0.28. We therefore used 0.3, to make the comparison closer. Our results are very similar to what Körding et al. [11] observed in human subjects (Fig. 4D). At both priors, the bias of the hand estimate toward the visual source is highest at the smallest disparity of 5° between the seen hand and the felt hand. This matches the auditory bias of human observers for the spatial disparity between the visual and auditory signals (Fig. 4D). The relative bias then falls, and the estimate moves toward the hand-alone estimate, the segregation regime, as the disparity grows large enough to be evidence for two causes. This is analogous to the model of Samad et al. [4] for the rubber hand illusion, where the felt hand and the seen hand are overlaid while they are close, and separated from each other once they are too far apart.

**Figure 4.**
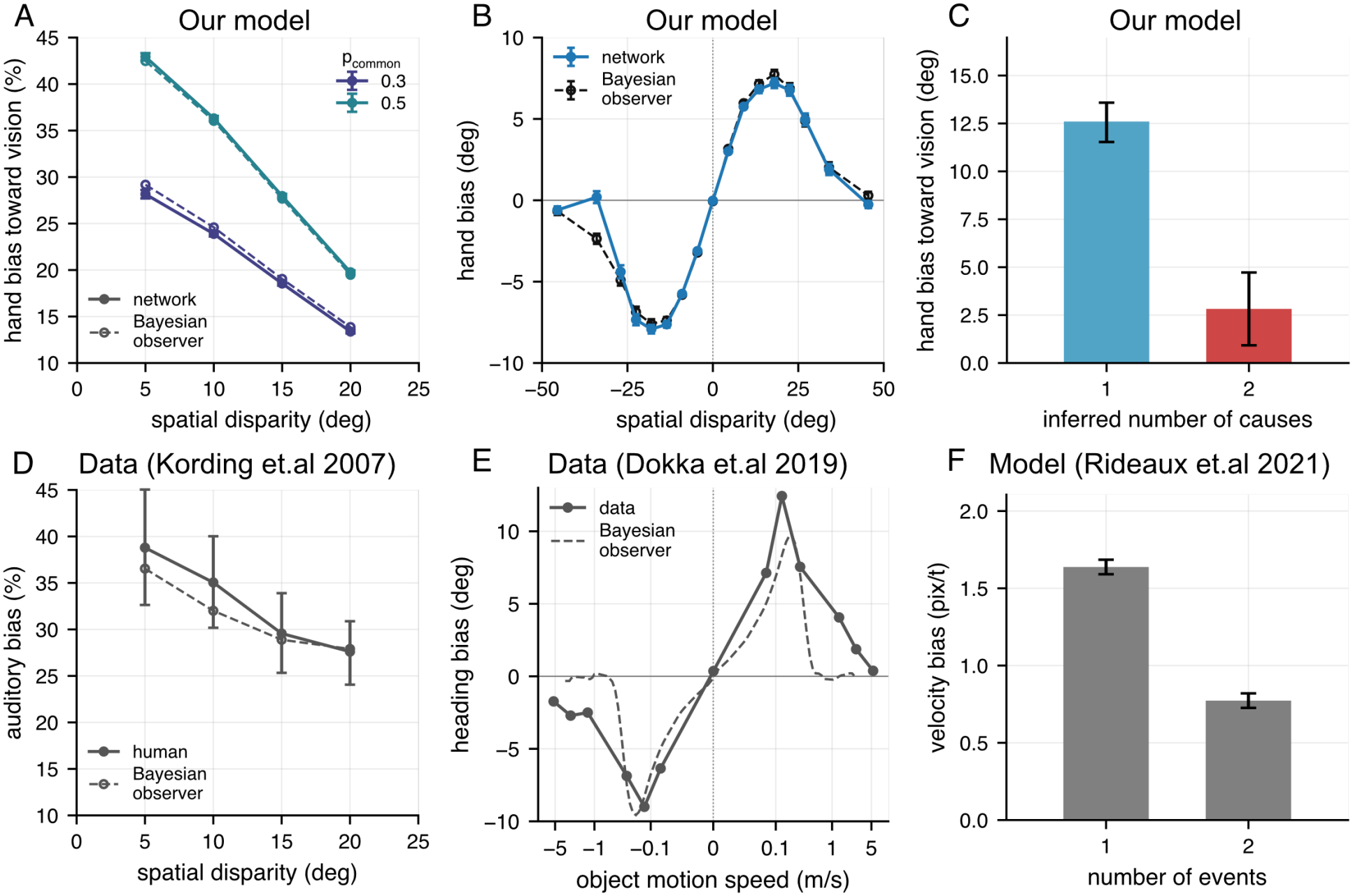
Our network reproduces the behavior of causal inference reported in experimental data. (A–C), Our model. (D–F), Results from earlier studies. **A**, Our model shows the same behavior than observed in human subjects in (D). At both priors, the bias of the hand estimation toward the visual source is highest at the smallest disparity between the seen hand and the felt hand. Then the bias decreases, and the estimate moves toward the segregation regime, as the disparity grows large enough to be evidence for two causes. **B**, Our model shows the same peaked dependence of the bias on disparity that was observed in human subjects in (E). The bias first increases with disparity, because the two cues are likely to come from one source and the estimate is weighted toward fusion. It then falls back toward zero at large disparity, where the two cues are evidence for two causes and the estimate relies on segregation. **C**, Our model shows the same effect of the causal inference on the bias that was observed in the model of Rideaux et al. [20] in (F), without a causal decision unit and without feedback. On trials with two true causes, the bias toward the visual source is larger when the network erroneously infers one cause than when it correctly infers two causes. **D**, Auditory bias of human observers in an audiovisual localization task, as a function of spatial disparity, with the prediction of the Bayesian observer (replotted from Fig. 2e of Körding et al. [11]). **E**, Heading bias of a representative human subject as a function of object motion speed in a dual-report task (visual condition; replotted from Fig. 2C of Dokka et al. [30]). **F**, Velocity bias of the MultiNet model of Rideaux et al. [20] on trials it judged to have one or two events, for visual and vestibular cues on its decision boundary. Error bars: bootstrapped 95% confidence intervals (replotted from Fig. 2E of Rideaux et al. [20]).

Fig. 4B shows the same signature of causal inference, with a different quantity, as Dokka et al. [30] reported in a dual-report task. In their task, human subjects reported whether an object seemed stationary or moving in the scene and judged their own heading at the same time . This allows them to separate self-motion from object motion. They found that the proportion of object stationary reports, and both the accuracy and the precision of the heading judgments, changed with the speed of the object, as causal inference predicts. They concluded that the brain uses causal inference to recognize object motion apart from self-motion. In their task, the heading bias was how far the perceived heading shifted from the true heading because the motion of the object is taken as part of the observer’s own self-motion.

Consistent with causal inference, they showed that this bias had a peaked dependence on object speed. Object speed in their experiment is the counterpart of the spatial disparity between the seen and the felt hand in our task. A larger value of object speed or spatial disparity in our experiment is stronger evidence that the two signals come from two causes. In their data (Fig. 4E), the bias first increased with object speed, and then fell back toward zero at higher speeds, where subjects always saw the object as moving. In our task, we found a similar curve (Fig. 4B). To make this comparison, we used trials similar to those of Dokka et al. [30]: the felt hand fixed at the mean of the prior, and the seen hand was shifted from it by a constant spatial disparity (4,000 trials per disparity). For panels B and C, we used a network trained with a prior probability of a common cause of 0.9, as in the model of Dokka et al. [30]. We also used a wider range of variance for prior distribution and proprioception inputs than our main network, so that our observations cover the same range as those reported in their study. The bias is the difference between felt hand estimation and proprioceptive input source. The hand bias increases at small disparities because the probability that they come from one source is high, so the estimate is weighted more toward fusion. This leads to large biases. At large disparities, however, the seen hand and the felt hand are so far apart and are evidence for two causes. The estimate then relies on segregation rather than fusion, and the visual information is no longer a useful cue to the true felt hand position.

In addition, Dokka et al. [30] found that human heading judgments were more biased by the object motion on trials in which observers reported the object as stationary (a single event) than trials in which they reported a moving object (two events). They compared the two reports at the object speeds where both possibilities were about equally frequent. They suggested this effect comes from feedback from the causal decision to the human judgments. Rideaux et al. [20] reproduced this effect in their network (Fig. 4F). Their network was trained to estimate self-motion and scene motion from visual and vestibular signals, and to infer whether the two signals came from one event or two. They split trials on the output of a causal decision unit in their network. Although their network has no feedback, the bias was still present. They explained the noise added to the signals moves the two signals closer so the network infers one event and gives a biased estimation. Interestingly, we observed the same effect in our network (Fig. 4C). Since we had no explicit causal decision unit, we split trials based the implied weight of the network on fusion. As shown in Fig. 4C, the bias on trials with an inference of one cause was significantly larger than trials with an inference of two causes (Welch’s t-test, p < 0.001). The Bayesian ideal observer showed the same split on the same trials. This shows that the inferred decision between one cause and two causes does not need to be fed back to the estimate, as Dokka et al. [30] suggested, and does not need a decision unit trained into the network, as in Rideaux et al. [20]. The effect can be reproduced by our feedforward network with no decision unit.

### 3.3 Uncertainty of causal structure in the variance output of our network

In the previous section, we used the uncertainty (variance) outputs of our network to estimate the integration weight. These variance outputs also show a trend that is another evidence for Bayesian inference in this task. The analytical solution on which we trained our network uses model averaging. When two hypotheses are averaged with weight *w*, the variance of the estimate is a mixture variance, which is different from the weighted average of the variances of the two hypotheses [28, 29]:

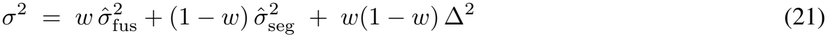

This mixture variance has two interpretable parts. The first two terms describe the uncertainty of each hypothesis separately, and we call them the within-component terms. The third term is the between-component term of model averaging, and it reflects the disagreement between the two hypotheses. Here 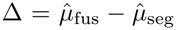 is the gap between the two hypotheses; so the term is the squared distance between them, multiplied by the weights on fusion (*w*) and on segregation (1*−w*). Critically, this term is only nonzero when the estimate is neither full fusion(*w* = 1) nor full segregation(*w* = 0). We interpret this term as the uncertainty about causal structure.

To visualize the between-component term of the variance, we binned the visual variance output of the main network by the analytical posterior. We plotted it together with the analytical mixture variance (on which the network was trained), the between component term, and the prediction of a fixed weight equal to the mean posterior (Fig. 5A). A fixed-weight model weights the two hypotheses with the same coefficient on every trial. It is therefore never uncertain about which hypothesis holds, and its variance contains only the uncertainty of the input measurements (first two terms in Eq. 21). This variance does not depend on the posterior, so it traces a flat line across the bins. In fact, it is what the network’s variance output would look like if the network carried no uncertainty about causal structure. As Fig. 5A shows, the network’s output is not flat. It rises through the intermediate bins, follows the analytical mixture variance, and is largest where the between component peaks, at an analytical posterior of about 0.2–0.3. At this point, a large part of the network’s reported uncertainty is uncertainty about causal structure rather than about measurement. This is meaningful, because a posterior of about 0.2 corresponds to a body-frame disparity larger than the fusion-segregation transition point of the network (4.92°; Fig. 3A). Here the network weights segregation more than fusion, but the causal relationship between the two sensory signals is still ambiguous. As the analytical posterior increases, the between component decreases to zero, because there is very little uncertainty about causal structure. This is where the weight on fusion is highest, and the network relies on fusion with high probability.

**Figure 5.**
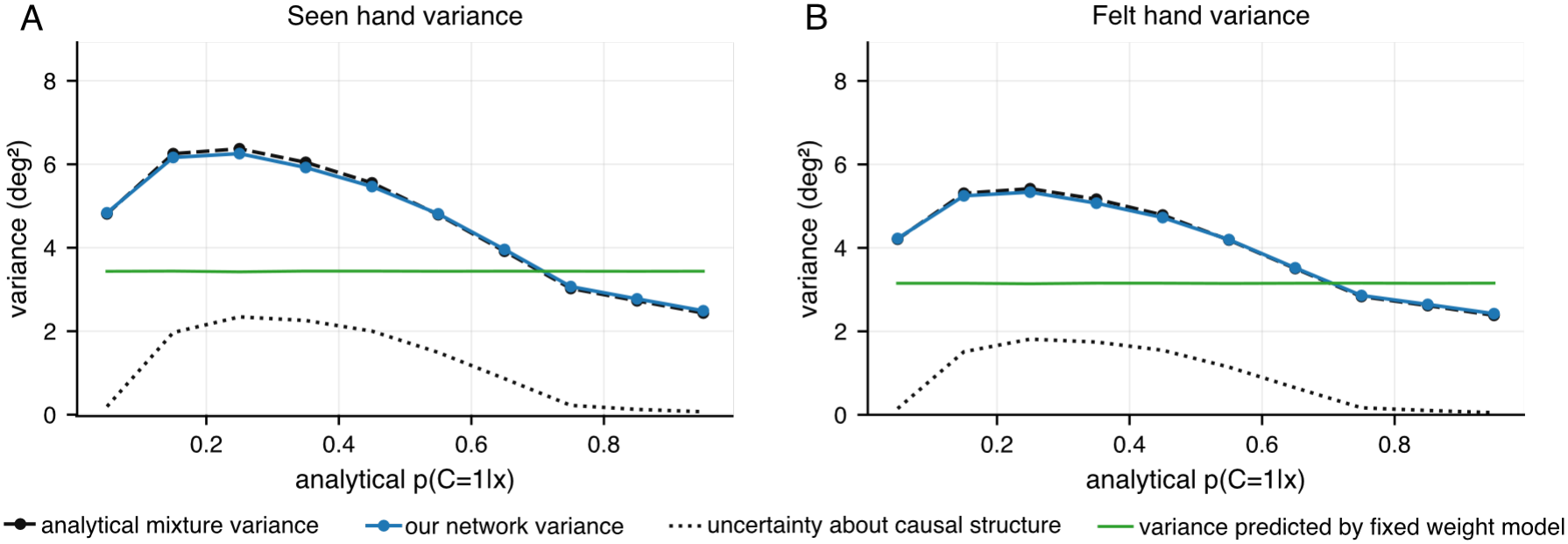
Uncertainty of causal structure appears in the variance output of the network. **A**, The seen hand variance of our network follows the analytical mixture variance and is not flat like the fixed-weight prediction. The between component term, *w*(1*−w*)Δ^2^, quantifies the uncertainty about causal structure. The seen hand variance rises in the intermediate bins and is largest where the between component term peaks, at an analytical posterior of about 0.2–0.3. In these bins, the network weights segregation more than fusion, but the causal structure is still ambiguous. Therefore, a large part of the variance is uncertainty about causal structure rather than about the measurements. As the posterior increases, the between component term drops to zero, and the network relies on fusion. **B**, The same pattern is observed for the felt hand variance.

Fig. 5B shows the same analysis for the proprioceptive variance output. It behaves the same way as the visual variance, which confirms that this observation is not specific to one channel. This between component term rises where the causal structure is ambiguous and vanishes where it is clear that the two measurements come from one cause and should be fused.

### 3.4 Effect of the prior on the network’s causal behavior

To test whether the network performs causal inference or follows a simpler rule, we asked whether its behavior changes with the prior, as the Bayesian framework predicts. In particular, the disparity at which the network changes from fusion to segregation should depend on the prior probability of a common cause, as in the Bayesian solution. To verify this, we trained 24 networks, at eight values of *p*_common_ from 0.2 to 0.9 crossed with three random seeds. Only the prior differs between these networks. For each network, we recovered the fusion weight and its fusion-segregation transition point as in Section 3.2, and compared them with same quantities of the analytical posterior under the same prior (Fig. 6).

**Figure 6.**
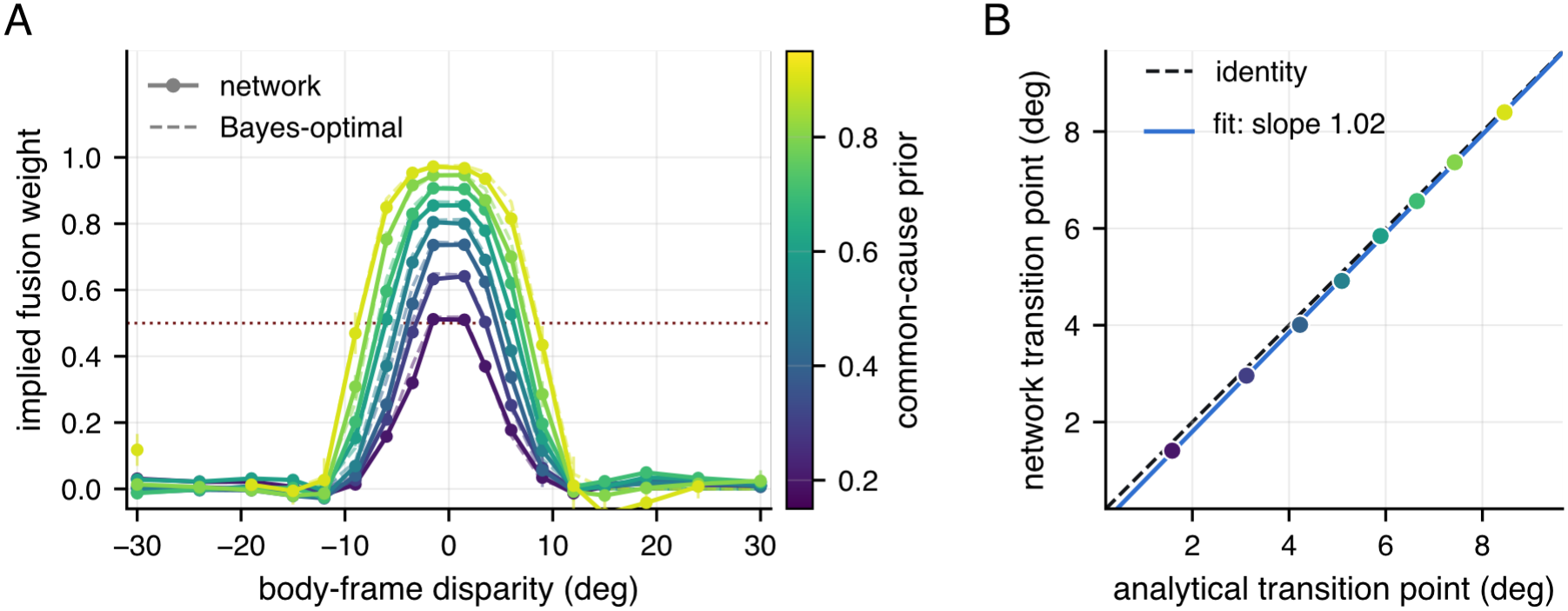
The causal behavior of the network changes with the prior, as the Bayesian framework predicts. **A**, The implied fusion weight of the network follows the analytical posterior at every prior. The weight is highest at small disparity and falls to zero at large disparity. As the prior increases, the curves shift upward. When a common cause is more likely, the network keeps combining the cues even when they are further apart. Solid lines show the network (mean*±*SEM over three seeds), and dashed lines show the analytical posterior. The dotted line marks the weight of 0.5 that defines the fusion-segregation transition point. **B**, The transition point of the network matches the analytical transition point across different priors (slope 1.02, *R*^2^ = 0.99). Error bars not shown because they are very small. The fusion-segregation transition point of the network for each prior are given in Table 1.

Fig. 6A shows the recovered weight for different priors plotted against body-frame disparity, and compared to the analytical posterior. As the figure shows, every curve reaches its maximum at small disparity and falls to zero at large disparity, and the curves shift upward as the prior increases. At every prior, the network curves closely follow the analytical curves. At a fixed disparity, the larger the prior, the more weight the network gives to fusion over segregation. In other words, when a common cause is more likely, the network keeps combining the cues even when they are further apart. Fig. 6B plots the fusion-segregation transition point of the network against the analytical transition point, one point per prior, with the identity line. As the figure shows, the points fall on the identity line and the fusion-segregation transition point of the networks closely follows the Bayesian prediction at each prior (Table 1).

**Table 1:**
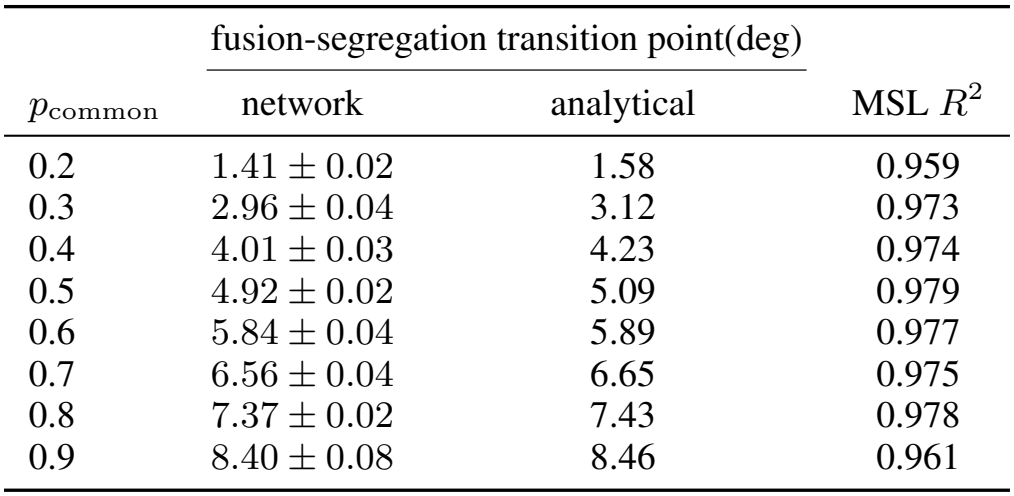
The network follows the Bayesian observer at every prior. At every value of *p*_common_, fusion-segregation transition point of the network is close to the analytical transition point, and the posterior can be decoded well from the multisensory layer (MSL). We trained 24 networks, at eight values of *p*_common_ crossed with three random seeds. The fusion-segregation transition point is the disparity at which the implied fusion weight crosses 0.5. We fitted it separately to the network’s implied weight and to the analytical posterior. MSL *R*^2^ is the held-out *R*^2^ for decoding the trial-wise posterior linearly from the MSL (Section 3.5), averaged over the three seeds.

|  | fusion-segregation transition point(deg) |  |  |
| *p*<sub>common</sub> | network | analytical | MSL *R*<sup>2</sup> |
|---|---|---|---|
| 0.2 | 1.41 ± 0.02 | 1.58 | 0.959 |
| 0.3 | 2.96 ± 0.04 | 3.12 | 0.973 |
| 0.4 | 4.01 ± 0.03 | 4.23 | 0.974 |
| 0.5 | 4.92 ± 0.02 | 5.09 | 0.979 |
| 0.6 | 5.84 ± 0.04 | 5.89 | 0.977 |
| 0.7 | 6.56 ± 0.04 | 6.65 | 0.975 |
| 0.8 | 7.37 ± 0.02 | 7.43 | 0.978 |
| 0.9 | 8.40 ± 0.08 | 8.46 | 0.961 |

Critically, the fusion-segregation transition point also separates causal inference from three alternative strategies that could have produced the behavior in Fig. 3. The first alternative is a network that responds to disparity alone. Such a network would decide whether to combine the cues based on how far apart they are, regardless of how likely a common cause is, so its implied weight would not change with the prior. In Fig. 6A, the eight curves would then collapse onto a single curve, and in Fig. 6B, the eight points would lie on a horizontal line. The second alternative is a fixed-weight model, in which the network combines the cues with the same weight on every trial. Such a network would show no transition at all, and every curve in Fig. 6A would be a flat line at a constant weight. The third alternative is model selection, in which the network commits to one hypothesis on each trial rather than blending the two. Such a network would fuse fully up to some disparity and segregate fully beyond it, so its weight would drop from one to zero as a step rather than as a gradual transition. Our network, in contrast, moves between the two hypotheses with the same gradualness as the Bayesian observer. Therefore, none of the three alternatives can describe its behavior.

### 3.5 Causal inference in the hidden layers and units of the network

To understand which mechanisms in the network lead to causal behavior, we looked inside its layers and units. Before looking for anything causal, we first checked where the reference-frame transformation is completed. Visual information is encoded in eye-centered reference frames, so it has to be transformed into the body frame, using eye position, before it can be combined with proprioceptive information. The causal decision depends on comparing the two signals in the same frame. Therefore, we need to know where in the network this comparison becomes possible. To do so, we calculated the reference-frame shift gain of the units in the SIL and the MSL (Fig. 7A and B). A gain of 0 means that the unit encodes position in the body frame, and a gain of +1 means that it still encodes position in the retinal frame. As Fig. 7A shows, the gains of the SIL units are centered at zero (median*−*0.05), but they are widely spread, so the transformation is not yet complete at this layer. In the MSL, in contrast, the gains cluster tightly at zero (median*−*0.03). So the transformation is more advanced in this layer (Fig. 7B). This reproduces the result we reported for the same architecture on a task with no causal decision [26]. Since the present network performs the same transformation as our previous network, we attribute any causal structure found here to the task rather than to the architecture.

**Figure 7.**
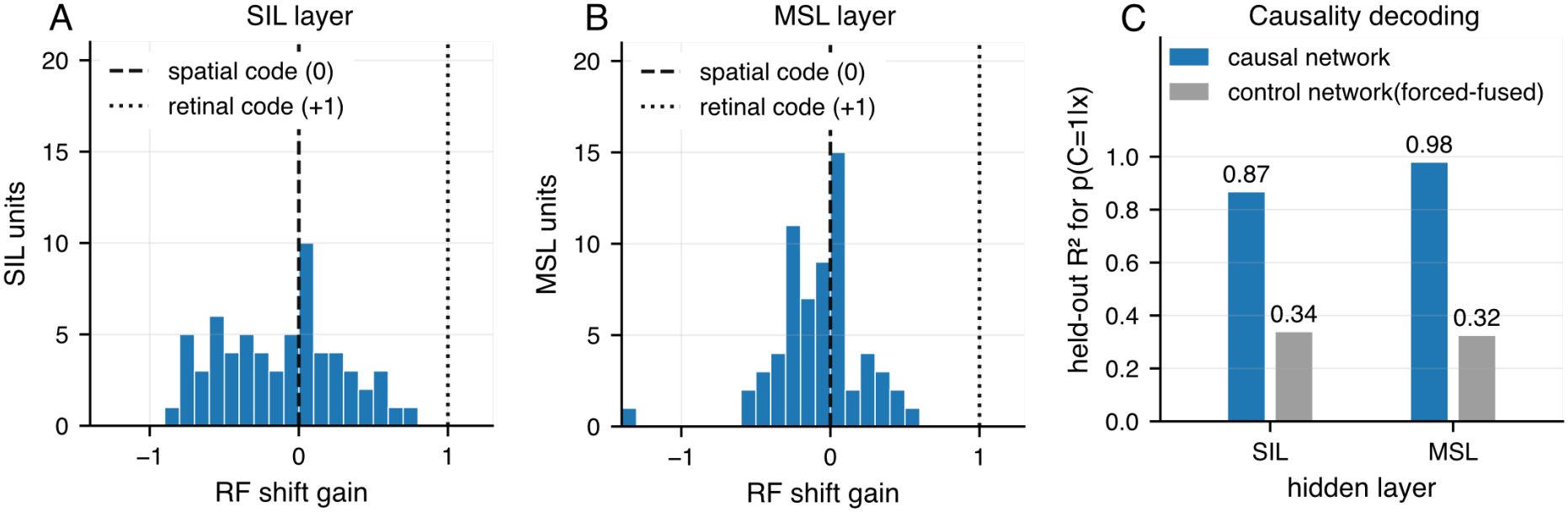
Reference-frame transformation and decoding of causal posterior. **A**, The reference-frame transformation is not yet complete in the sensory input layer (SIL). The shift gains of the SIL units are centered at zero (median *−*0.05), but they are widely spread. A gain of 0 (spatial code) means that the unit encodes position in the body frame, and a gain of +1 (retinal code) means that it still encodes position in the retinal frame. **B**, The transformation is completed in the multisensory layer (MSL), where the gains cluster more tightly at zero (median *−*0.03). **C**, The posterior probability of a common cause can be decoded linearly from both hidden layers of the causal network, though it is decoded best from the MSL. The forced-fusion control network has the same architecture and inputs, but this does not build the common-cause posterior because the task does not need it. Values above the bars are the held-out *R*^2^. The same pattern holds across the 24 networks of the prior sweep (Table 1).

We then asked whether the posterior probability of a common cause is present inside the network, first at the level of each layer and then at the level of single units. As described in Methods, the network was never shown the trial-wise posterior. Therefore, if the posterior can be decoded from the hidden activity, the network must have implicitly computed it there. To find out, we decoded the posterior linearly from each hidden layer using ridge regression with *α* = 1.0. Fig. 7C shows the decoding *R*^2^ from the SIL and from the MSL, for the causal network and for the forced-fusion control network.

As Fig. 7C shows, the posterior is decodable at both hidden layers of the causal network, with *R*^2^ above 0.8, and it is decoded best at the MSL (*R*^2^ = 0.98). This is similar to what has been shown in the brain. Causal inference is distributed across a cortical hierarchy involving anterior intraparietal sulcus [18, 32]. In our network, the posterior is already readable at the sensory input layer but is more readily decodable from the multisensory layer. The same pattern appeared across all 24 networks of different priors (Table 1).

Does this decodability only reflect the inputs? To test this, we applied the same decoder to the forced-fusion control model (Fig. 7C). The control model has the same architecture, receives the same inputs and was trained with the same procedure, but only on fused targets, so it was never asked for anything causal. As the figure shows, its common-cause posterior decoding is poor at both layers (*R*^2^ = 0.32 at the multisensory layer). The two networks differ only in their training targets. The contrast between them demonstrates that the same inputs, through the same layers, do not construct posterior probability unless the task needs it. Although decidability is a weak criterion for a probabilistic representation [33], the decoding result supports the behavioral results of our work.

Given the high decoding accuracy of the posterior probability of a common cause, we next asked how the layer is organized at the level of single units. Specifically, we asked whether the units of the network resemble the neurons known to be involved in multisensory integration. Multisensory neurons are commonly divided into congruent neurons, which prefer the same direction for both cues, and opposite neurons, which prefer opposite directions [19]. Opposite neurons are thought to encode the disagreement between the cues [20, 34], which is the quantity that causal inference requires [31]. We therefore examined whether these classes of units appear in a network that had to perform causal inference without an explicit causal decision unit. Fig. 8 shows the results over the 100 seed networks of our main configuration. It shows the mean tuning of the congruent and opposite classes and the four most common tuning patterns of the intermediate class (Fig. 8A to F), the distribution of the congruency index and the number of units in each class per network (Fig. 8G to H), and the comparison with the forced-fusion control network (Fig. 8I).

**Figure 8.**
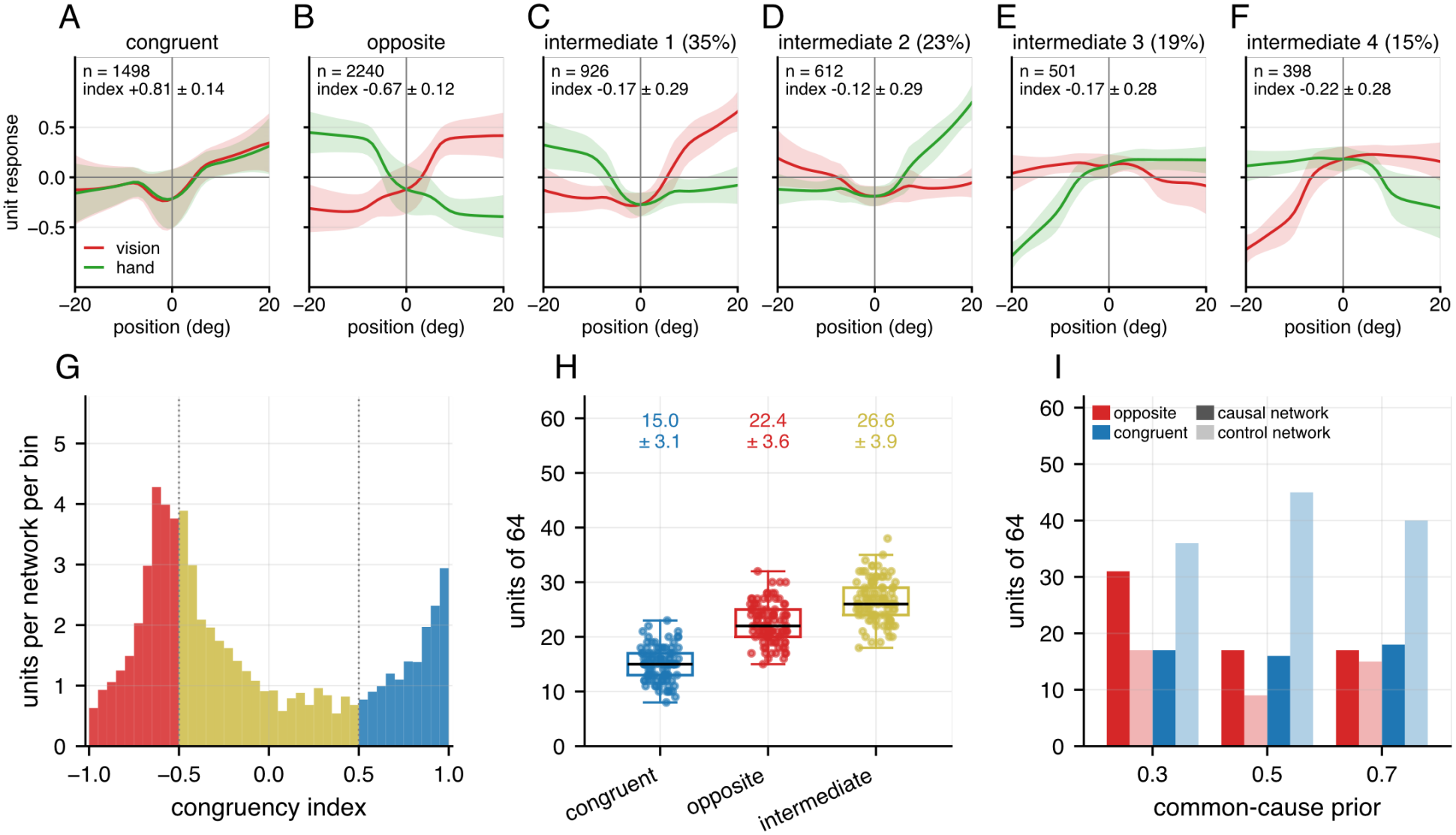
Predominant opposite tuning in units of the multisensory layer across (most) priors. **A**, Congruent units have the same tuning for both cues. **B**, Opposite units rise with one cue and fall with the other, so they can signal disagreement between the cues. **C** to **F**, The four most common tuning patterns of the intermediate units. Most intermediate units have a negative congruency index and are closer to the opposite units. In (A–F), curves show the mean tuning (*±* sd across units) to a sweep of the visual cue (red) and of the hand cue (green), with the other cue and the eyes at 0°, pooled over the 100 networks of the main configuration. Curves are normalized per unit. Each panel gives the number of units and the mean *±*sd congruency index. Titles of (C–F) indicate each pattern’s share of the intermediate class. **G**, The congruency index leans toward opposite tuning: the opposite units and most intermediate units have a negative index. Units are shown per network per bin and colored by class. **H**, The opposite class outnumbers the congruent class in 88 of the 100 networks. Each point is one network, with the mean *±*sd of each class above. **I**, The causal task shifts the tuning of the layer from congruent toward opposite. At each prior, the forced-fusion control network (light) has fewer opposite units and more than twice as many congruent units as its causal network counter-part (dark). The causal network has the most opposite units at the smallest prior (0.3), where a larger portion of trials relies on segregation.

As Fig. 8 shows, the units fall into different types depending on how they respond to the two sensory signals. The congruent class (Fig. 8A) has the same tuning for both cues. The opposite class (Fig. 8B), in contrast, rises with one cue and falls with the other, which is why units of this class can signal disagreement between the cues. Intermediate units have different response patterns, and we show the four most common patterns found in our network (Fig. 8C to F). Most intermediate units have a negative congruency index and are closer to opposite units’ tuning. Considering the number of opposite units and most intermediate units with a negative congruency index, most units of the MSL lean toward opposite tuning (Fig. 8G, H). Across the 100 seeds of our main configuration, the opposite units outnumber the congruent ones in 88 of the 100 networks. This tuning of the opposite units follows the disagreement between the cues, which Rideaux et al. [20] linked to the decision to keep the cues apart.

We also compared the number of units in each class with the forced-fusion control model. Each control model received exactly the trials of its causal network counter-part but was trained on fused targets only. As Fig. 8I shows, at each prior, the control model has fewer opposite units than the causal network trained on the same trials. In addition, the causal network has the most opposite units at the smallest prior on a common cause (0.3). This makes sense: when the prior is smaller, a common cause is less likely and a larger portion of trials relies on segregation rather than fusion, so the network needs more opposite units. At each prior, the control model also has more than twice as many congruent units as its causal network. This shows that the causal task changes which tuning dominates the layer; when the network has to keep the cues apart on some trials, its tuning shifts from matched toward opposite tuning. This is evidence that the opposite units exist because of the causal task. Also, the same inputs through the same architecture, produce fewer units that encode disagreement when the task does not require the cues to be kept apart. Therefore, a causal judgment does not need to be reported; it is enough that the targets depend on the causal structure.

To investigate whether the behavior depends on either class of units, we clamped the units of one class to their mean activation across trials, measured the behavior of the network, and repeated this over the 100 seeds (Fig. 9). We clamped a whole class of units while the read-out stayed as trained. Removing any class changed the behavior in every network, but removing the same number of arbitrary units had a similar effect (dotted lines in Fig. 9A). Fig. 9A shows how each removal changes the weight on the fused estimate. Without the congruent units, the weight falls to near zero once the cues clearly disagree, similar to the intact network. Without the opposite or the intermediate units, however, the weight never comes down to zero, and the network keeps combining the cues with a large weight even at large disparity. A random lesion of the same size has the same effect. To compare each class with a random lesion directly, we calculated the z-score of the difference between removing each class and removing the same number of random units, in all 100 networks (Fig. 9B). In the fusion regime, removing the opposite units reduces fusion more than removing random units does (mean *z* =*−*1.61), while removing the intermediate units increases it (mean *z* = 1.92). In the segregation regime, no class differs significantly from a random lesion of the same size.

**Figure 9.**
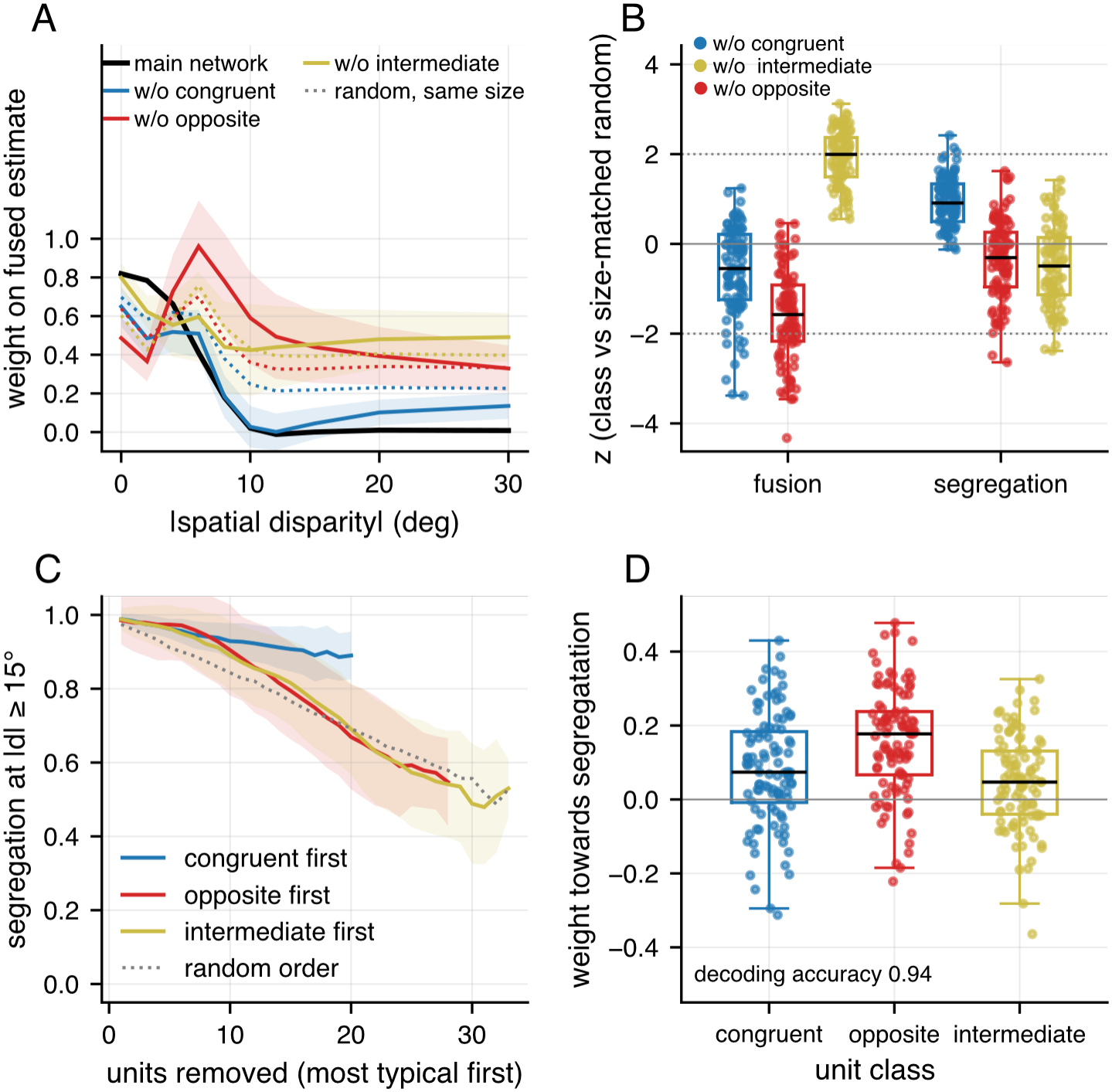
Opposite units contribute most to segregation. Each class was clamped to its mean activation in 100 networks of the main configuration. **A**, Removing any class changes the behavior, but removing the same number of random units has a similar effect (dotted lines). Without the congruent units, the weight on the fused estimate falls to near zero once the cues clearly disagree, similar to the intact network. Without the opposite or the intermediate units, the weight never comes down to zero. Lines show mean *±*sd over networks, with the read-out kept as trained. **B**, In the fusion regime, removing the opposite units reduces fusion more than a random lesion of the same size does, and removing the intermediate units increases it. In the segregation regime, no class differs significantly from a random lesion within a network. Each point is the *z*-score of one class lesion against 100 random lesions of the same size in one network, and dotted lines mark *z* =*±*2. The *z*-scores are small within a network, but every class mean differs from zero across networks (Holm-corrected *p≤*2.5 *×*10^*−*4^). **C**, Removing each congruent units one at a time changes segregation far less than removing random units does. But removing the opposite or the intermediate units changes it about as much as random removal does. **D**, The opposite units weigh more toward segregation than the congruent units (*p* = 0.001) and the intermediate units (*p <* 10^*−*6^).

To determine what each class contributes when it is removed gradually, we removed one unit at a time, the most typical unit first, and measured segregation at large disparity (|Δ| *≥* 15°) against the removal of as many random units (Fig. 9C). Removing the congruent units changes segregation far less than removing random units does, whereas removing the opposite or the intermediate units changes it about as much as removing random units does. This shows that the congruent units hold limited information that the network needs for segregation.

To compare our network with the decision units of [20], we added a read-out of the network’s own causal decision after training. We labeled each test trial as fused when its implied weight was above 0.5 and as segregated otherwise, as in (Fig. 4C), and fitted a logistic read-out from the multisensory layer to this label. The decision can be decoded from the layer with an accuracy of 0.94, and the read-out gives the opposite units more weight toward segregation than the congruent and the intermediate units (Fig. 9D). This is similar to what Rideaux et al. [20] found in their trained decision units, where the opposite units mainly promoted the decision to keep the cues apart. In our network, this pattern appears without any causal target.

### 3.6 Reference-frame transformation in the causal decision

As we showed in Fig. 7A and B, the reference-frame transformation is gradually completed across the SIL and the MSL, as part of the causal inference in our network. The network transforms retinal information using eye position. In this process, the uncertainty of eye position is added to the uncertainty of visual information (Equation 5), so it enters the causal inference. Note that the noise of the eye signal, its measurement variance 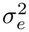, sets the uncertainty of the eye position: the larger 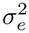, the less certain the network and the observer are about where the eyes point.

To test the effect of this uncertainty, we trained networks with different levels of eye-signal noise, while all other values were fixed, and repeated this for three seeds. We used eye-signal noise with a variance *σ*_e_^2^ centered on 0.09, 1, 4 (main configuration), 16 and 64 deg^2^. Eye-signal noise adds to the variance of vision in the body frame (Equation 5), so the transformed visual cue becomes more uncertain. According to the Bayesian observer, when the eye signal is precise, the transformed visual cue is precise as well. It then carries a large weight in fusion, and even a small disagreement between the cues leads to the inference of two causes. However, when the eye signal is noisy, the transformed visual cue is more uncertain and carries less weight in fusion, and the inference of two causes occurs only at larger disagreements. To test this prediction, we measured the fusion window at each level of eye-signal noise. As shown in Fig. 10A, the fusion window of our network grows with the noise, similar to a Bayesian observer. In this way, the network compensates for the uncertain eye position and keeps fusing the two sensory signals over a wider range of disparities.

**Figure 10.**
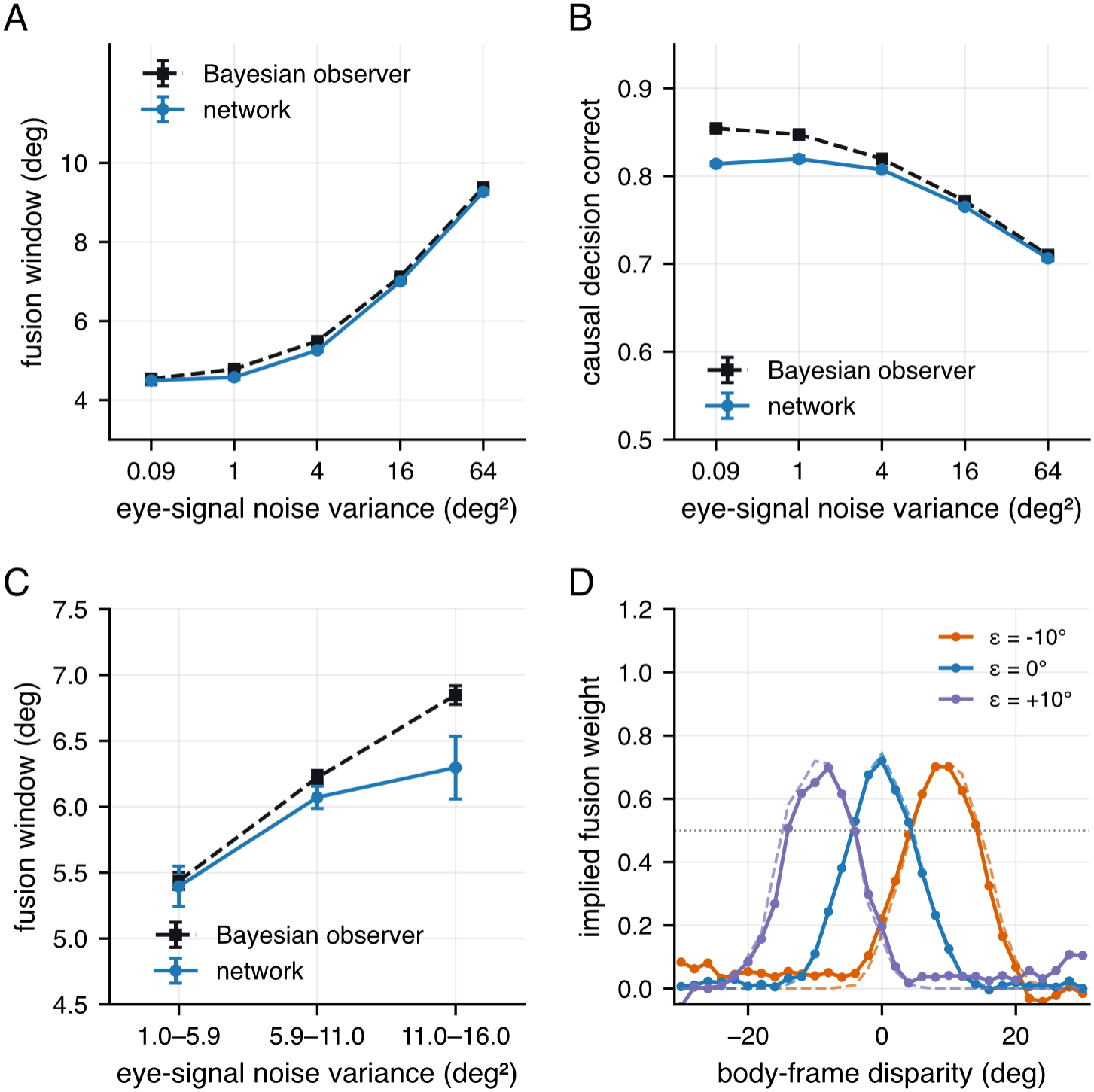
The reference-frame transformation is part of the causal inference. **A**, The fusion window of the network widens with eye-signal noise, similar to that of the ideal observer. Noise in the eye signal makes the transformed visual cue less precise, so the inference of two causes occurs only at larger disagreements between the cues. **B**, The causal decision accuracy of the network falls with eye-signal noise, similar to that of the ideal observer. When the eye signal is noisy, the disagreement between the cues is a less reliable indicator of the causal structure. Causal accuracy is the fraction of trials with a correct causal decision. **C**, The network reads the reliability of its eye signal on each trial from the spike count of the eye population. The fusion window of the network widened with the noise of each trial. Trials are binned by the eye-signal noise variance of the trial. **D**, An error *ε* injected into the eye signal shifts the implied fusion weight of the network along the true disparity, as it shifts the posterior of the ideal observer with the same signal (dashed lines). With *ε* = +10°, the network fuses the cues around a disparity of −10°, and with *ε* = *−*10°, around +10°, where the transformed visual cue agrees with the felt hand.

Next, we counted the number of trials with a correct causal decision at each level of eye-signal noise. As Fig. 10B shows, the causal accuracy of the network falls together with that of the ideal observer with a noisy eye signal, from slightly below it at low noise to the same value at high noise. This is consistent with the finding that noise in the parameters of a reference-frame transformation widens and distorts the posterior of the transformed signal [35]. When the eye-signal noise is larger, the disagreement between the transformed visual cue and the proprioceptive cue is a less reliable indicator of the causal structure, so the network makes more errors in its causal decision. Previous studies have also shown that transformation noise lowers the weight of the transformed cue [36–38]. In visuo-proprioceptive reaching, rolling the head to an eccentric angle, which makes the transformation noisier, lowers the weight of the transformed cue [39] and makes judgments of a target relative to the unseen hand more variable [40]. Our result extends this finding to the causal decision.

The network also reads the reliability of its eye signal trial by trial. In the wide-range configuration, the eye variance was drawn from 1 to 16 deg^2^ (sd 1 to 4°) on every trial. The network had to infer this from the spike count of the eye population alone. As Fig. 10C shows, the fusion window of the network still widened with the noise of each trial, by about two thirds as much as that of the ideal observer. No behavioral study has varied the reliability of the eye signal from trial to trial (this would be hard to achieve), so this widening is a theoretical prediction. However, a closely related observation is that people widen their safety margin when reaching around an obstacle with the head rolled to one shoulder. Head roll makes the transformation noisier, and people’s movement policy accounts for the uncertainty of the transformation [41].

Another way to show how the causal behavior depends on eye position is to inject an error into the eye signal. According to the Bayesian observer, adding an error *ε* to the eye measurement shifts the transformed visual cue by *kε*. The trials that the observer fuses should then no longer be those with zero true disparity, but those with a disparity of *−kε* (Equations 4 and 5). Interestingly, the implied fusion weight of the network shifts in the same way and follows the observer with the same signal (Fig. 10D): with *ε* = +10° the network fuses the cues around a disparity of −10°, and with *ε* =*−*10° around +10°. A wrong gain on the eye signal, or no eye signal at all, also changes the network’s behavior in the same way as it changes the observer’s (not shown. Note that the network never saw any of these manipulations during training). This is similar to what has been shown in humans: a biased estimate of head roll, caused by noise in the neck muscle spindles, shifts the transformed cue and biases the reach by a fixed amount [42]. It is also the behavior that human observers show for spatial constancy. Atsma et al. [43] for saccades and Perdreau et al. [44] for whole-body motion showed that people integrate a small displacement of a visual target across the movement with its position before the movement, as if the object had not moved. A large displacement, in contrast, is treated as coming from a separate cause, and in both studies Bayesian causal inference explained this switch better than integration or separation alone. Our network shows the same switch for errors in the transformed cue: a small error is fused, and a large one is interpreted as a second object. It does so without ever being trained on a displacement, as the ideal observer would. The transformation is therefore part of the inference. The fusion window, the errors and the accuracy of the causal decision all follow the noise of the transformation.

## 4 Discussion

In this study, we proposed that causal inference can be performed by a simple feedforward network that is trained only to estimate the position of the hand and its associated variability, without a dedicated unit for the causal decision. We used our recent network, which performed multisensory integration across reference frames [26], and added causal structure to its inputs. The network showed causal behavior: the weight on the fused estimate that we recovered from its outputs followed the prediction of Bayesian model averaging. This weight also followed the Bayesian prediction across different priors on a common cause. In addition, the network reproduced patterns of causal inference reported in humans, and its single units resembled the congruent and opposite neurons reported in multisensory areas such as MSTd [19]. Here, we first compare our network with previous models of causal inference. We then discuss the predictions of our results for perception and body ownership. Finally, we discuss the limitations of our network and directions for future work.

### 4.1 Comparison with other models of causal inference

Several trained network models have addressed causal inference. One of the most recent is the network of Rideaux et al. [20], whose observations we also compared with ours (Fig. 4C, F). They trained their network with binary units that reported whether the difference between the two cues was larger than a fixed criterion. This is a disparity heuristic rather than a posterior. Also, they set a decision boundary of 0.5 on the output of these units, so their network selects one causal structure on each trial. Another concern with trained networks is that their solutions can differ across initializations. For example, the recurrent networks of Wierda et al. [45] were trained on a multisensory decision, and their strategy and unit composition diverged across initializations. Our networks, in contrast, converged to the same solution in different configurations of input uncertainty (Fig. 4B, C). They also converged across random seeds: at the level of single units, the opposite class outnumbered the congruent class in 88 of the 100 networks (Fig. 8H).

Other models are hand-built with a constrained structure, and they arbitrate between causal structures without any training [21, 22, 24, 25, 46]. For example, Ursino et al. [47] varied the prior in a model that was built to study how the prior is encoded in its synapses. In addition, most models of causal inference receive the sensory signals in a common reference frame [4, 11, 30]. But Shivkumar et al. [48] modeled the choice of reference frame in motion perception as causal inference over a hierarchy of causes. In their model, the reference frame is inferred, whereas in our network it is known. Instead, the noise of the reference-frame transformation affects the causal decision (Section 3.6). A future network could do both, by inferring which reference frame applies and transforming the signals between frames.

### 4.2 Predictions for perception and body ownership

Our results lead to several predictions for perception. First, the reported uncertainty of the position estimate may rise where the causal structure is ambiguous, even when sensory noise is held fixed (Fig. 5). Second, the cortical eye-position signal is unreliable for some time after a saccade [49, 50]. Just after a saccade, visuo-proprioceptive fusion should therefore give way to segregation more often. Third, the balance between congruent and opposite cells should depend on how often the cues disagree in an animal’s experience. In our networks, the excess of opposite units shrinks as the prior on a common cause rises (Fig. 8I).

Another prediction of our network concerns body ownership. Vision must be transformed into the body frame before it can be compared with proprioception, so the noise of this transformation enters the causal decision (Section 3.6). The spatial window of the rubber hand illusion should therefore widen when eye-position uncertainty rises, for example at eccentric gaze or in darkness, in the same way as the fusion window of our network widens with eye-signal noise (Fig. 10A, C). Previous behavioral studies have shown that body ownership follows causal inference. Samad et al. [4] showed that the illusion weakens with the distance between the seen hand and the felt hand. Chancel et al. [5] showed that body ownership depends on the uncertainty of the cues, and the illusion became more likely when visual noise increased. Adding proprioceptive noise by muscle vibration also made the illusion more likely, which was best explained in the causal inference model by a change in the prior on a common cause [51]. These studies changed the uncertainty of the cues themselves, but not the uncertainty of the transformation between them. Our network therefore suggests a new quantitative test, in which only the eye-position uncertainty is changed and the effect on the illusion is measured.

The same prediction can be tested at the neural level. Human behavior in the rubber hand illusion follows causal inference, and our network shows the same behavior. If the brain uses a similar mechanism, the same effect should appear in the areas involved in multisensory integration of the hand. In these areas, a common cause is inferred over a range of disparities between the seen hand and the felt hand. This range should also widen with eye-position uncertainty. Causal inference of body ownership has been localized to posterior parietal cortex [52] and studied in macaque frontoparietal circuits [53, 54]. In the same circuits, during reaching, neurons encode the hand, the eye and the target relative to one another [55, 56]. These circuits are therefore where this prediction could be tested.

### 4.3 Limitations and future directions

Our model has some limitations that can be the subject of future work. First, our network is static and feedforward. It has no temporal binding windows, no recalibration [17, 57], and no postdiction, in which later input reshapes an earlier percept through causal inference [58]. However, we purposely chose a simple network to show that a feedforward network is already enough to produce the decision-conditioned bias (Fig. 4C). Dokka et al. [30] had attributed this bias to feedback from the causal decision. Second, the world we simulated is simplified. It has one spatial dimension and a flat reaching geometry, whereas real reaching is three-dimensional [27]. This should be addressed in future extensions of this network. Third, we purposely used simple units. Future extensions of the network might shed light on the functional role of heterogeneity in connectivity structures and cell types [59–61]. Furthermore, we only considered a specific class of probabilistic population codes (PPCs), in which neuronal activity, with Poisson variability, scales with the reliability of each signal [62]. Other classes of population coding have also been suggested [63–65]. Orhan and Ma [23] showed that generic networks perform probabilistic inference, including causal inference, without any constraint on the type of sensory coding. We therefore expect that a different population code should not affect the ability of our network to perform causal inference. However, it is not clear how different coding schemes change the specific solution that the network finds. Future work should therefore test other population codes, as well as other sensory modalities, in this network.

## Acknowledgments

The research was undertaken thanks in part to funding from the Connected Minds Program, supported by Canada First Research Excellence Fund, Grant #CFREF-2022-00010. The work was also supported by the Natural Sciences and Engineering Research Council of Canada and the Canada Foundation for Innovation.

